# Comparative dopaminergic neurotoxicity of inhaled and ingested trichloroethylene in experimental rodent models

**DOI:** 10.64898/2026.12.07.771950

**Authors:** Allie M. Smith, W. Travis Goldsmith, Ashley Wise, Neda Ilieva, Briana R. De Miranda

## Abstract

Trichloroethylene (TCE) is a metal degreasing agent and ubiquitous environmental contaminant. Epidemiological evidence shows that exposure to TCE elevates the risk for Parkinson’s disease (PD). Previous experimental studies have reported dopaminergic degeneration in rodents exposed to TCE, with most using oral ingestion as a delivery mechanism, despite inhalation being the primary route of exposure in humans. Because TCE delivered through ingestion undergoes first-pass hepatic metabolism, we hypothesized that experimental ingestion models require higher doses of TCE to induce similar dopaminergic neurodegeneration severity compared to inhalation, which could account for some translational concerns between rodents and humans. To this end, we developed an inhalation exposure system for experimental TCE exposure assays that better recapitulate the predominant exposure route and dose in human populations. In the current work, we describe the methodology and engineered components required to produce this model system and compare dopaminergic neurodegeneration-related outcomes in ingestion and inhalation models. Our findings indicate that inhalation of TCE is significantly more potent than oral ingestion, requiring lower concentrations to produce equivalent dopaminergic neurodegeneration from the substantia nigra and striatum in rats and mice. We also demonstrate the consistency and stability of a TCE inhalation exposure system as a method to deliver this volatile organic solvent in rodents.

## Introduction

Trichloroethylene (TCE) is an organic solvent with current and historical use in industrial applications, including in metal degreasing and previously as a dry-cleaning agent ^1^. TCE was once reported to be the most common organic contaminant in groundwater and is a widespread contaminant in ground soil within the US and throughout the world ^1,2^. TCE is highly volatile and can rapidly evaporate from these contamination sources, resulting in the vapor intrusion of TCE into residential homes and businesses ^3^. TCE is classified as a Group 1 carcinogen by the International Agency for Research on Cancer (IARC) due to strong evidence from experimental and human data that exposure increases risk for kidney cancer, with more limited evidence suggesting that it increases the risk for liver cancer and non-Hodgkin lymphoma ^4^.

Epidemiological evidence also shows the neurotoxic effects of TCE in relation to Parkinson’s disease (PD). Population data from Camp Lejeune, a military base in North Carolina that previously had vast contamination of drinking water with solvents including TCE, showed that individuals living on base for at least three months during the contamination period (1953-1987) have an increased PD risk (OR 1.68; 95% CI, 1.39-2.07) ^5^. Recent evidence has also demonstrated that individuals exposed to ambient TCE levels by living near industrial sites utilizing TCE also have an increased PD risk (RR, 1.10; 95% CI 1.08-1.13) ^6^. Furthermore, individuals living in proximity to a dry cleaning business have a dose-dependent increased risk for PD ^7^.

Individuals can be exposed to TCE through three routes of exposure: consumption of contaminated water (**ingestion**), **dermal** contact through direct handling of the solvent or through contaminated sources such as water, and **inhalation** of TCE vapor, with passive inhalation being the primary route of exposure in humans ^1^. Despite clear evidence that inhalation is the primary route of TCE exposure, most experimental rodent studies have primarily utilized oral gavage ^8–12^, or intraperitoneal injection ^13,14^ for delivery of TCE in adult rodents. Low-dose exposure in drinking water has also been characterized in models of developmental neurotoxicity ^15–19^ and immune sensitization (e.g., systemic lupus erythematous ^20–24^), the latter of which also test experimental dermal exposure through skin painting ^25–28^.

In the case of PD-related neurodegeneration, no experimental studies had reported inhalation as a route of exposure prior to our initial characterization in 2023 ^29^. While oral administration models do have environmental relevance to neurodegeneration ^30–34^, translatability of results to humans is more limited as metabolism of TCE is dependent on the route of delivery. TCE administered through oral routes of exposure is primarily metabolized and partially detoxified by the liver prior to entering circulation to the rest of the body, including the brain ^35^. However, inhalation of TCE results in less first-pass hepatic metabolism than ingestion, with greater absorption occurring first in the lungs where perfused blood then enters the CNS, providing a more direct route to the brain than TCE delivered through oral gavage ^36,37^. Furthermore, as TCE is a small and highly lipophilic molecule, direct olfactory to brain absorption is also possible through the olfactory epithelium. Thus, inhalation of TCE represents a significant risk for neurotoxic outcomes in the brain.

Initial experimental studies examining dopaminergic degeneration after exposure to TCE used high levels (e.g. 1000 mg/kg) via oral gavage in young adult Fischer 344 rats ^9,10,12^. However, these doses are outside the range of most human exposures ^38^, providing a biological basis to connect epidemiological data with TCE-induced neurotoxicity, but ultimately lacked strong environmental relevance. Our lab previously published that a lower dose of TCE administered via oral gavage (200 mg/kg) in aged Lewis rats similarly resulted in the loss of dopaminergic neurons in the substantia nigra (SN) after 6 weeks of exposure ^11^, demonstrating that age, and possibly rat strain, was a factor in dopaminergic vulnerability to TCE. However, we suspected that significant liver metabolism of TCE necessitated the high oral dose in experimental studies, and inhalation would be both necessary to align with human exposures and more potent for brain-related toxic outcomes. To this end, our lab characterized neurodegeneration phenotypes in mice and rats in a novel model of passive TCE inhalation relative to Occupational Safety and Health Administration (OSHA) workplace exposure limits ^39^. In the current work, we describe the method development for constructing a volatile organic compound (VOC) inhalation exposure system to recapitulate inhalation of chlorinated solvents in rodents. We also provide a direct comparison of inhalation versus oral ingestion exposure conditions in the loss of dopaminergic neurons from the SN in rats and mice and contrast the dose and efficacy of each route as it relates to TCE-induced neurotoxicity. Importantly, we found that while high doses of ingested TCE cause neurodegeneration in rats, this was not reflected in mice within the same temporal range. Additionally, we discuss the required infrastructure, engineering, and expertise required for constructing, implementing, and maintaining an inhalation exposure system for TCE exposure.

## Methods

### Chemical reagents

TCE (CAS 79-01-6) was purchased from Sigma-Aldrich (St. Louis, MO). Handling and disposal of TCE was carried out following guidelines established by the University of Alabama at Birmingham Environmental Health and Safety and the University of Pittsburgh Environmental Health and Safety.

### Inhalation Chamber Development

An inhalation system was designed and constructed to expose rodents to vaporized TCE (IEStechno, Morgantown, WV). A diagram of the system is shown in **Figure 1a** and an image of the installed system is shown in **Figure 1b**. In this system, liquid TCE is drawn into a 5 or 10 mL glass syringe, which is then placed in a syringe pump (1010, New Era Pump Systems, Inc., Farmingdale, NY). The syringe pump injects the liquid TCE through a line and into a glass tee. Compressed air is dried then HEPA and carbon filtered and fed into either: 1) a mass flow controller (MFC) (Alicat Scientific, Inc., Tucson, AZ) for the TCE exposure, or 2) a rotameter to provide air to the VEH group. The air from the MFC is passed through a heated line that warms the air to a temperature that would produce full vaporization of the liquid TCE. A thermocouple within the line measures air temperature and is regulated through a heater controlled with a software feedback loop. The heated air passes into the glass tee where it vaporizes the TCE liquid. The vapor then travels through a PTFE line and is introduced into a multi-port disperser at the top of the exposure chamber (Cube 150, IEStechno, Morgantown, WV). The 150-liter exposure chamber was fabricated from stainless steel and could individually house up to 36 mice or 12 rats within single segments, or up to 60 mice within combined segments (mice grouped with cage mates). Air is sampled from the chamber at 0.5 liters per minute (LPM) and the TCE level measured with a volatile organic compound meter (TVOC 2, ION Science Inc, Stafford, TX) calibrated to 100 PPM isobutylene with an appropriate calibration factor applied for TCE. The TVOC 2 is calibrated daily before exposures. The real-time temperature and relative humidity (HMP60, Vaisala, Helsinki, Finland) and pressure (Model 264, Setra Systems, Inc., Boxborough, MA) are measured within the exposure chamber (**Figure 1f)**. The exhaust from the exposure chamber is HEPA and carbon filtered before being released into the chemical safety hood that houses the system for operator safety. Analog sensor signals are digitized (USB-6001, NI, Austin, TX) and software was developed (IEStechno, Morgantown, WV) to monitor, regulate and record system variables (**Figure 1c)**. The software employs a feedback loop to control the user-defined target TCE concentration by adjusting the syringe pump speed in real-time with a tuned proportional-derivative controller. The TVOC 2 calibration routine was also automated within the software. Use of the inhalation system and safety and standard operating procedures are approved by UAB Environmental Health and Safety.

**Figure 1.**
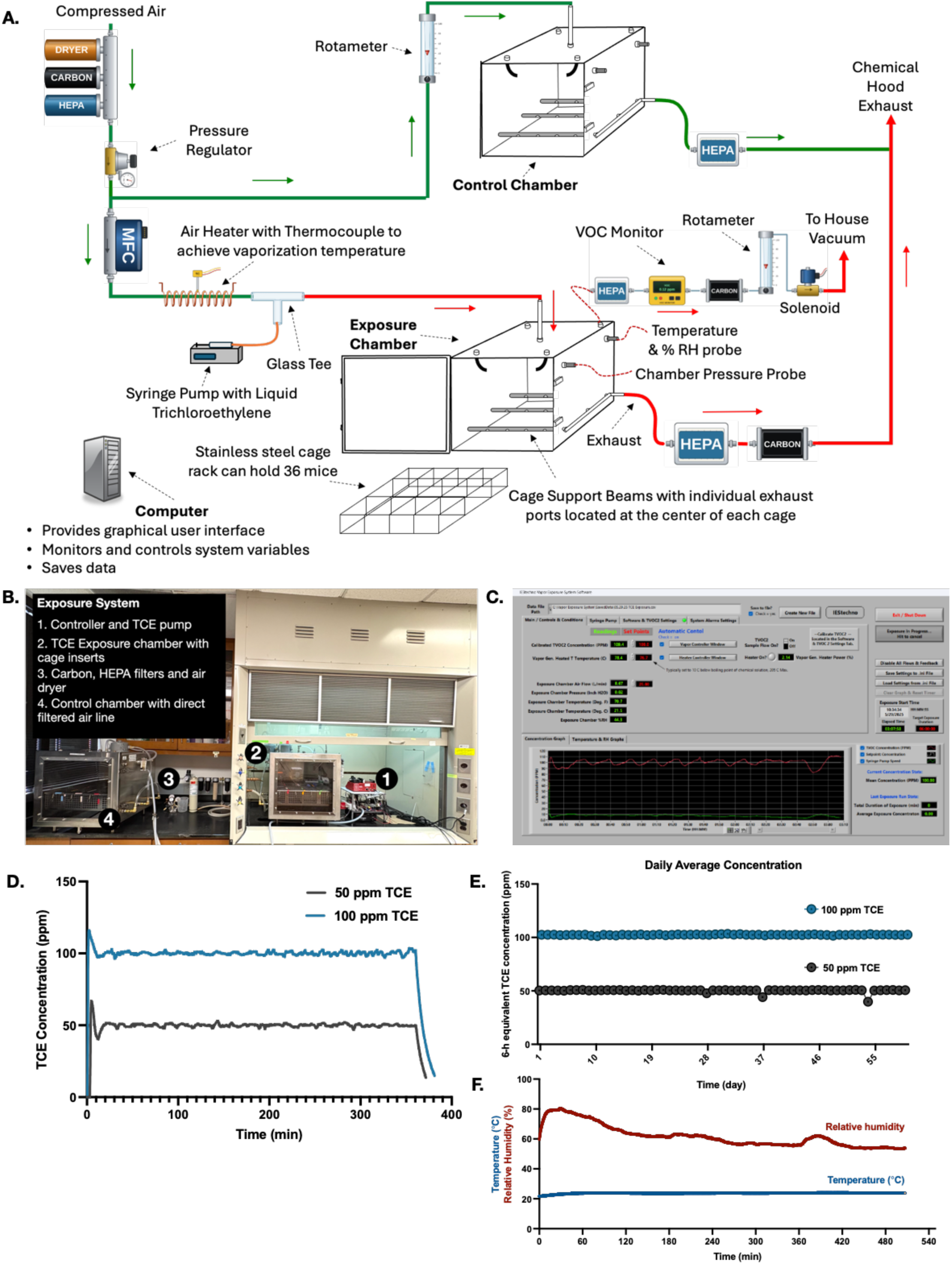
Development of volatile inhalation exposure system for rodents. (**A**) Block diagram of inhalation exposure system for trichloroethylene (TCE) vapor and air controls. (**B**) Installed system within a certified chemical fume hood. (**C**) Automated system for exposure control. (**D**) Real-time concentration measurements conducted with a volatile organic compound meter calibrated to TCE during a typical daily inhalation exposure with target concentrations of 100 ppm TCE (blue line) and 50 ppm TCE (black line). (**E**) Average daily TCE concentration over 60 exposure days. Drop in 50 ppm from shorter duration chamber days when animals are removed for behavioral assays. (**F**) Single-day representative temperature and humidity plots.

To establish an exposure protocol, groups of TCE or VEH mice were exposed 6 hours a day, 5 days a week for 12 weeks for a total of 60 inhalation exposures. The target time weighted average (TWA) concentration of TCE was 100 PPM. The real-time chamber concentration of TCE during a typical exposure day is shown in **Figure 1d**. For technician safety, the exposure chamber was not opened immediately after the TCE vapor generation ended and the concentration within the chamber quickly dropped during this short period (after the 6-hour exposure time was completed). For this reason, we are reporting the “6-hour equivalent concentration” which takes the additional exposure period into account. This value is equal to the day’s average concentration multiplied by the total time, divided by six hours. The measured 6-hour equivalent TCE TWA concentration for the 60 exposures **(Figure 1e)** was 102.4 ± 0.045 PPM (mean ± SE). Chamber temperature (24.1 ± 0.093) and relative humidity (62.6 ± 0.759) were maintained at suitable levels for animal comfort. Metadata from 100 ppm and 50 ppm exposures are available in **Supplemental Table 1** and **Supplemental Table 2**.

### Inhalation Studies

#### Animals

Adult male and female Lewis rats were obtained through Envigo from a retired breeding program (Indianapolis, IN). Adult male and female C57BL/6J mice were obtained from Jackson Laboratory (Bar Harbor, ME). All rodents were provided filtered water and standard chow *ad libitum*. Rodents were maintained at 50-60% humidity and 72-74°C on a 12-hour light/dark cycle. At the termination of exposure, mice and rats were euthanized via a lethal dose of pentobarbital followed by transcardial perfusion with phosphate-buffered saline (PBS), and tissue was harvested. All animal experiments were approved by the Institutional Animal Care and Use Committee (IACUC) at the University of Alabama at Birmingham.

#### TCE Administration

Animals were randomly assigned to TCE or vehicle control (VEH) groups. Animals assigned to the TCE group were exposed TCE via a whole-body inhalation exposure system within a chemical fume hood as described above). Animals assigned to the VEH group were placed in an identical exposure chamber and were exposed to HEPA filtered room air. Mice were exposed to 100 ppm TCE or VEH for 7 hours a day for 12 weeks. Concentrations of TCE were monitored continually throughout exposures as noted above. To account for differences in metabolic rates between mice and rats, rats were exposed to a lower TWA of 50 ppm TCE or VEH for 7 hours per day for a duration of 8 weeks. Rats were exposed in a whole body exposure system as previously described^29^. In brief, for rat exposures, TCE concentrations were monitored using a Honeywell MiniRAE3000 photoionization detector (PID) that was placed at the level of the rat. This PID monitor was equipped with an 11.7 UV lamp, and the correction factor for TCE was 0.43.

#### Published protocol for TCE inhalation in rodents

Briana De Miranda, Travis Goldsmith 2026. Inhalation Chamber Protocol: Trichloroethylene (TCE). protocols.io https://dx.doi.org/10.17504/protocols.io.eq2lym6rwlx9/v1

### Oral Gavage Studies

#### Animals

Adult male and female Lewis rats were obtained through Envigo from a retired breeding program (Indianapolis, IN). Adult male and female C57BL/6J were obtained from Jackson Laboratory (Bar Harbor, ME). Rodents were provided with standard rodent chow and filtered water *ad libitum*. Rodents were maintained on a 12-hour light/dark cycle. At the termination of TCE exposure, mice and rats were euthanized via a lethal dose of pentobarbital followed by PBS transcardial perfusion. All animal experiments were approved by the Institutional Animal Care and Use Committee at the University of Pittsburgh and University of Alabama at Birmingham.

#### TCE Administration

Animals were randomly assigned to TCE or VEH groups. For TCE oral gavage administration, TCE was dissolved in premium olive oil (Trader Joe’s, Monrovia, CA). Rodent weights were recorded daily. Rodents were administered either olive oil (VEH) or 200 mg/kg TCE based on recorded individual weights. Rats were administered a single daily oral gavage for 6 weeks, and mice were administered a single daily oral gavage for 8 weeks.

#### Striatal Terminal Intensity

Striatal sections were sectioned at 35μm at a one-sixth sampling fraction, spanning the rat and mouse striatum. Sections were stained for tyrosine hydroxylase (TH), and intensity was detected using an infrared secondary antibody (IRDye® 680, LI-COR Biosciences). Sections were imaged on a LI-COR Odyssey and were analyzed using LI-COR Odyssey software (V3.0, LI-COR Biosciences, Lincoln, NE). For mouse oral gavage studies, sections were imaged on a Nikon AX confocal microscope, and mean intensity for each image was analyzed using Nikon NIS-Elements Advanced Research software (Version 4.5, Melville, New York). Results are reported in arbitrary fluorescence units as striatal TH intensity.

### Stereology

Nigral sections were sectioned at 35μm at a one-sixth sampling fraction. Sections were stained for TH. For rat and mouse inhalation and mouse oral gavage studies, dopaminergic neuron counts were quantified using a protocol adapted from Cao et al., 2010 ^40^. Stereological analysis was performed using an MBF Biosciences Widefield microscope employing Stereo Investigator software (Killion Center for Neurodegeneration and Experimental Therapeutics Core, UAB) using unbiased stereology methods. For quantitative analysis, brightfield images were used. Stereological analysis for the rat oral gavage studies were performed using an adapted protocol from Tapias et al., 2013 ^41^. Sections were stained for TH and counterstained for Nissl NeuroTrace Dye (640, Life Technologies) and DAPI. Sections were imaged using a Nikon 90i fluorescent microscope equipped with a Renishaw linear encoded microscope stage (Prior Electronics), high N.A. plan fluor/apochromat objectives, and a Q-imaging Retiga cooled CCD camera (Center for Biological Imaging, University of Pittsburgh). For quantitative analysis, fluorescent images were used to colocalize TH, Nissl, and DAPI-positive signal. Fluorescent representative images were processed using Nikon NIS-Elements Advanced Research software (V4.5, Nikon, Melville, NY). Results for all studies are reported as the number of TH-positive cell bodies within the SN.

### Statistical Analyses

All data are expressed as mean ± SEM. Striatal TH intensity and stereological results are represented as the percentage of the control. Comparisons across routes of exposure were made using an ordinary 2-way analysis of variance (ANOVA), where source of variation is reported as “exposure” (e.g., VEH or TCE) or “route” (e.g., ingestion or inhalation), with a Sidak multiple comparisons test. Statistical analyses were performed using GraphPad Prism (Version 11.1.0). Statistical outliers were excluded using the extreme studentized deviate (Grubb’s test, *α* = 0.05).

## Results

Immunohistochemistry for TH in striatal brain sections in rats revealed a significant main effect of exposure (*p* = 0.0215, **Figure 2c**) by 2-way ANOVA, with TCE exposed rats having reduced striatal intensity compared to VEH exposed rats. Additionally, there was a significant main effect of route (*p* < 0.0001, **Figure 2c**), with striatal intensity being reduced in rats in the inhalation cohort compared to rats in the ingestion cohort. A significant interaction effect of exposure and route was also revealed (*p* = 0.0215, **Figure 2c**). Multiple comparisons revealed a significant reduction in striatal TH intensity in rats after ingestion of 200 mg/kg TCE for 6 weeks compared to VEH exposed rats (*p* = 0.0310, **Figure 2c**), as previously reported^11^. Inhalation of 50 ppm TCE for 8 weeks in rats also resulted in a significant reduction in striatal intensity compared to VEH exposed rats (*p* < 0.0001, **Figure 2c**). Furthermore, rats exposed to TCE via inhalation had significantly reduced striatal intensity compared to rats exposed to TCE via ingestion (*p* = 0.0094, **Figure 2c**).

**Figure 2.**
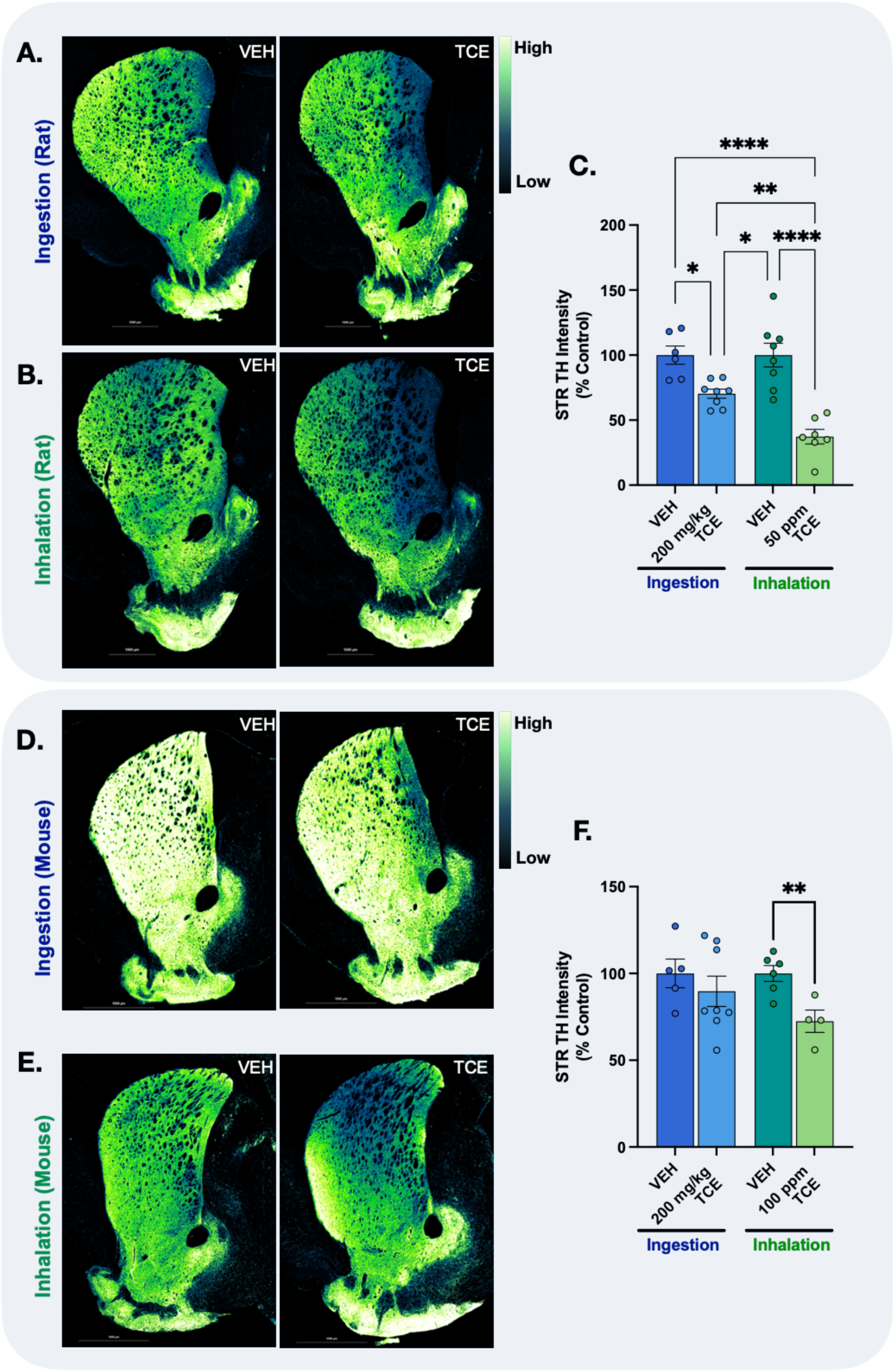
Comparative analysis of dopaminergic terminal density in the rodent striatum from inhaled or ingested TCE. Representative images (4X) of striatal sections of rats exposed to (**A**) 200mg/kg TCE via ingestion or (**B**) 50ppm TCE via inhalation. (**C**) Quantification showed significant effects of exposure (*p* = 0.0215) and route (*p* < 0.0001). Interaction effects were also found (*p* = 0.0215). Quantification showed a reduction in striatal terminal intensity as shown by tyrosine hydroxylase (TH) intensity in rats exposed via ingestion (*p* = 0.0310) and via inhalation (*p* < 0.0001) compared to VEH exposed rats. Representative images (4X) of striatal sections of mice exposed to (**D**) 200mg/kg TCE via ingestion or (**E**) 100ppm TCE via inhalation. (**F**) Quantification showed a significant effect of route (*p* = 0.0313), with no effect of exposure (*p* = 0.3032). There were no differences in striatal TH intensity in mice exposed to TCE via ingestion compared to VEH exposed mice (*p* = 0.9252). Mice exposed to TCE via inhalation had significantly reduced striatal intensity compared to VEH exposed mice (*p* = 0.0071). Data are represented as the mean ± SEM; TH intensity is expressed in pseudo-color using the represented scale of low intensity (dark green) and high intensity (light green to white).

Stereology revealed a significant main effect of exposure (*p* < 0.0001, **Figure 3c**), with rats exposed to TCE having significantly lower dopaminergic neuron counts in the SNpc compared to VEH exposed rats. Multiple comparisons revealed that rats exposed to 200 mg/kg TCE via ingestion had significant loss of dopaminergic neurons in the SNpc compared to VEH exposed rats (*p* < 0.0001, **Figure 3c**). Rats exposed to 50 ppm TCE via inhalation also had significant loss of dopaminergic neurons compared to VEH exposed rats (*p* < 0.0001, **Figure 3c**).

**Figure 3.**
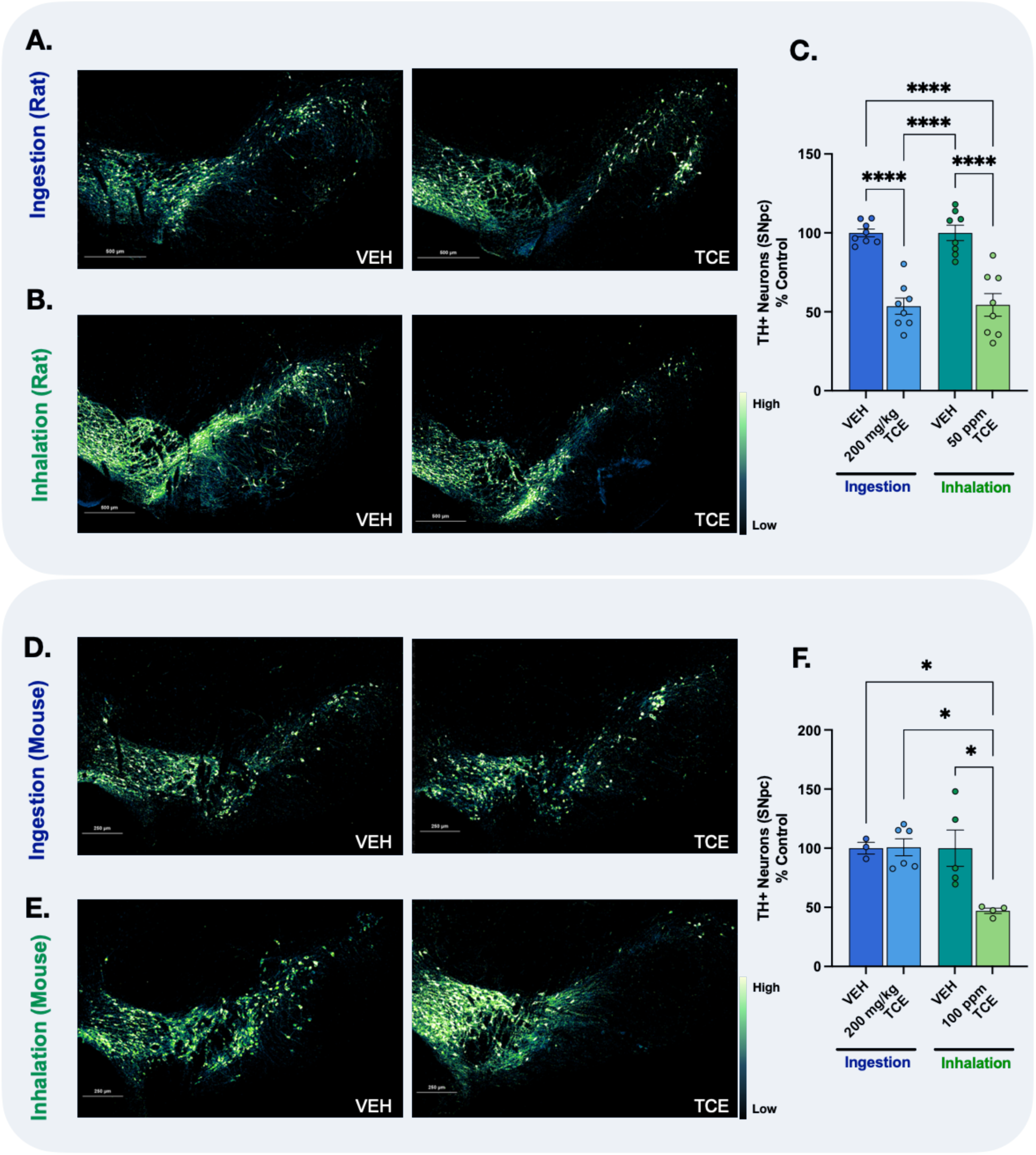
Comparative analysis of dopaminergic neurodegeneration in the rodent substantia nigra from TCE inhalation or ingestion. Representative images (10X) of rats exposed to (**A**) 200 mg/kg TCE via ingestion or (**B**) 50ppm TCE via inhalation. (**C**) Quantification showed a significant main effect of exposure (*p* < 0.0001), with no effect of route (*p* = 0.9387). Quantification showed a significant loss of dopaminergic neurons from the SNpc in rats exposed via ingestion (*p* < 0.0001) and in rats exposed to TCE via inhalation (*p* < 0.0001) compared to their VEH exposed counterparts. Representative images (10X) of mice exposed to (**D**) 200mg/kg TCE via ingestion or (**E**) 100ppm TCE via inhalation. (**F**) Quantification showed a significant main effect of exposure (*p* = 0.0261) and route (*p* = 0.0226). An interaction effect was also found (*p* = 0.0226). There were no significant differences in dopaminergic neuron counts of mice exposed to TCE via ingestion (*p* > 0.9999). Mice exposed to TCE via inhalation had significantly reduced counts of dopaminergic neurons in the SNpc compared to VEH-exposed controls (*p* = 0.0151). Data are represented as the mean ± SEM; TH intensity is expressed in pseudo-color using the represented scale of low intensity (dark green) and high intensity (light green to white).

In mice, a significant main effect of route (*p* = 0.0313, **Figure 2f**) was revealed by 2-way ANOVA in which mice in the inhalation cohort had significantly reduced intensity compared to mice in the ingestion cohort. Post-hoc analyses demonstrated that mice exposed to 100 ppm TCE via inhalation had significantly reduced striatal terminal intensity compared to VEH exposed mice (*p* = 0.0071, **Figure 2f**).

In the mouse cohorts, stereology revealed a main effect of route (*p* = 0.0226, **Figure 3f**), with mice in the inhalation cohort having reduced dopaminergic cell counts compared to mice in the ingestion cohort. There was also a main effect of exposure (*p* = 0.0261, **Figure 3f**) with TCE exposed mice having lower dopaminergic cell counts compared to VEH exposed mice. Additionally, there was a significant interaction effect of exposure and route (*p* = 0.0226, **Figure 3f**). Multiple comparisons revealed that mice exposed to 100 ppm TCE via inhalation had significantly dopaminergic cell loss compared to VEH exposed mice (*p* = 0.0151, **Figure 3f**). However, there were no differences in dopaminergic cell counts between mice exposed to TCE via ingestion and VEH exposed mice (*p* > 0.9999, **Figure 3f**). Cell counts were significantly reduced in mice exposed to TCE via inhalation compared to mice exposed to TCE via ingestion (*p* = 0.0102, **Figure 3f**).

## Discussion

TCE is a widespread environmental contaminant. The solvent has been historically released into the soil, groundwater, and air surrounding industrial sites, with the majority of environmental TCE resulting from atmospheric releases^1^. Further, TCE released into groundwater can form aqueous plumes, which not only contaminate drinking water sources but also pose inhalation risk when TCE vaporizes from contaminated water, particularly when heated^42^. When deliberately discharged or accidentally released into soil, TCE poses a risk for vapor intrusion into residential or commercial buildings, sometimes occurring years after the original deposition of the solvent^43^. In soil, TCE can remain sorbed or be released (desorbed), depending in part on the physical properties, mineral content, and overall composition of the soil^44^. For instance, organic matter and clay content influence sorption of TCE in soil, which affects transportation of the vapor phase to the ground surface^44^. Soil temperature and moisture levels also affect solvent desorption and vaporization^45–47^, resulting in changing vapor release across different climate conditions. Thus, TCE exposure occurs predominately though inhalation, with risk for ingestion mostly in areas with contaminated water, and dermal exposures occurring through occupation or direct use of the solvent as a cleaner. Notably, both ingestion and dermal routes also pose inhalation risks given the high volatility of TCE.

TCE is predominantly metabolized through oxidation by cytochrome P450 (CYP P450), via the CYP2E1 isoform, and can also undergo metabolism through glutathione conjugation, though at lower rates^48^. The liver is the primary site of TCE oxidative metabolism, but other organs, such as the kidneys, can metabolize TCE via both P450 oxidation and glutathione conjugation^48^. Experimental studies that use intraperitoneal or oral routes introduce systemic TCE into the hepatic portal system, which passes primarily through the liver for first-pass elimination prior to circulation throughout the body, significantly reducing the concentration of non-metabolized TCE that is available to enter the brain^35^. In contrast, inhalation of TCE results in rapid distribution through the lungs and the perfused blood within the respiratory system and is then distributed throughout the rest of the body^48^. Therefore, as inhaled TCE mostly bypasses hepatic first-pass elimination, this route provides the greatest concentration of unchanged (parent) or minimally metabolized TCE that reaches the brain^1,35^. Furthermore, inhalation of TCE results in contact with nasal epithelium, where the highly lipid soluble small molecule could diffuse directly into olfactory centers of the central nervous system. To this end, TCE inhalation has specific and potent implications for neurotoxicity.

Experimentally, oral or ingestion exposure is a more cost-effective and simple option for delivery of TCE, and it has been used by multiple research groups to investigate the neurotoxic effects of the solvent. As it relates to dopaminergic neurodegeneration, a range of oral gavage doses have been reported, spanning from 200 mg/kg^10,11^ to 1,000 mg/kg^10,12^ in rats and mice. Dosing regimens have also ranged in rodents from 1 week^9^, 6 weeks^10–12^, or 8 months of exposure^8^. In our previous work, we demonstrated that age also likely plays a role in vulnerability to dopaminergic neurodegeneration from TCE, as a daily oral dose of 200 mg/kg for 6 weeks in aged rats was sufficient to result in significant dopaminergic neuron loss from the SN^11,49^, a dose which was not previously reported to cause significant neurodegeneration in young rats^10^. These data suggest that TCE delivered through oral routes of exposure limit some effects of neurotoxicity, necessitating the use of higher doses to induce neurodegeneration due to hepatic first-pass elimination, as well as the rapid metabolism of TCE by rodents compared to humans^50–52^. This is supported by our findings in mice that TCE ingestion did not result in significant dopaminergic degeneration, whereas TCE inhalation induced approximately 50% loss of dopaminergic neurons, even at a much lower dose^29^. Furthermore, low-dose TCE inhalation caused greater loss of dopaminergic terminals in the striatum compared to high-dose ingestion in rats.

While TCE inhalation has the strongest environmental relevance for most exposures and is very likely more potent for its neurotoxic effects, recapitulating passive exposure under experimental conditions requires significant infrastructure, investment, and expertise. As described, the inhalation exposure system developed for use by our research group to assess mechanisms of neurodegeneration in rodents exposed to TCE entailed numerous custom and commercially available components, including sensitive VOC monitoring equipment to ensure consistent and accurate vapor concentrations (see **Figure 1**). Infrastructure requirements, such as large chemical fume hoods and pressurized air, need to be available and consistent with the ability to be maintained at sufficient flow rates to ensure safety. Finally, daily operation of the inhalation chamber requires personnel with both engineering and laboratory animal training for accurate calibration and rodent handling. In short, both the initial investment and continuous operation of an exposure system to deliver TCE are high. However, the resulting data provide a more environmentally relevant exposure system to test the biological underpinnings of PD from TCE exposure, as well as a platform to model neurodegeneration in rodents with broad applicability to idiopathic PD and nearly limitless tractability of dose and schedule.

The current method development and model validation focused solely on dopaminergic neurodegeneration from the nigrostriatal tract, which represents only one, albeit central, pathological outcome related to PD. This current dosing paradigm was designed using the US OSHA permissible exposure limit (PEL) for an 8-hour workday, which is currently set at 100 ppm^53^, calculated as TWA. These reported experimental conditions do not preclude that lower doses of TCE may trigger pathogenic cascades that later result in PD neurodegeneration, such as αSyn misfolding^54^ or immune dysregulation^24,55–58^, and more sensitive measures of dysfunction such as transcription or gene regulation. Likewise, the current paradigm does not account for lag time between exposure and neurodegeneration onset, which is hypothesized to occur in human PD^59^, and could help explain how low-dose exposures that occur in early or midlife may be exacerbated during aging^60^. Ongoing studies in our lab are currently assessing the mechanisms of these paradigms.

Epidemiological and experimental evidence now show TCE exposure is a key environmental risk factor for PD. However, the cellular and molecular pathological mechanisms that contribute to neurodegeneration need additional mechanistic investigation. Inhalation of TCE provides a more potent and relevant route of exposure for the brain but requires significant investment and infrastructure. As the concern for TCE contamination grows, it is important to integrate translationally relevant models with sensitive and rigorous biological outcome measures. The rates of PD worldwide continue to rise^61,62^, and it has become increasingly necessary to characterize the roles of environmental contaminants on idiopathic PD. An understanding of the cellular mechanisms behind solvent-induced neurodegeneration will be critical in understanding potential prevention or therapeutic strategies.

## Declaration of interests

**☐ The authors declare that they have no known competing financial interests or personal relationships that could have appeared to influence the work reported in this paper.**

**☒ The authors declare the following financial interests/personal relationships which may be considered as potential competing interests:**

Briana De Miranda reports financial support was provided by National Institute of Environmental Health Sciences. W. Travis Goldsmith reports a relationship with IEStechno that includes: employment.

## CRedIT Authorship Contribution Statement

**Allie Smith:** Formal Analysis, Investigation, Writing-Original Draft, Writing-Review & Editing, Visualization

**Travis Goldsmith:** Methodology, Software, Formal Analysis, Writing-Original Draft, Writing-Review & Editing, Visualization

**Ashley Wise:** Formal Analysis, Investigation, Writing-Review & Editing

**Neda Ilieva:** Formal Analysis, Investigation, Writing-Review & Editing

**Briana De Miranda:** Conceptualization, Methodology, Formal Analysis, Investigation, Writing-Original Draft, Writing-Review & Editing, Visualization, Supervision, Project Administration, Funding Acquisition

## Funding

This work was supported by NIH/NIEHS (R01ES034846) to BRD.

## Notes

https://dx.doi.org/10.17504/protocols.io.eq2lym6rwlx9/v1

